# Similar Muscle Synergies Can Arise from Distinct Motor Unit Coordination Patterns

**DOI:** 10.64898/2026.12.11.773290

**Authors:** Minglei Bai, Yanjuan Geng, Vincent C. K. Cheung

## Abstract

Muscle synergies are often regarded as fundamental, invariant units of motor coordination because they remain stable across tasks. However, they are often derived from muscle-level electromyographic signals (EMG), which represent summation of the activity of many motor units (MUs). Stable muscle synergies therefore need not imply invariance at the MU level. We tested this using simulations and experiments. In simulations, different MU input patterns that implemented the same muscle synergies, distributed to MU partitions within or across muscles, did not influence the muscle synergies’ recoverability from EMG. In the experiment, traditional surface EMG (13 muscles) and high-density EMG (hd-EMG, 8×8 grid) were recorded concurrently from the same upper limb, allowing identification of both muscle synergies and MU synergies. Twenty adults performed six pinch tasks at three force levels. Muscle synergies were highly similar across conditions. Yet, in 5 subjects with sufficient hd-EMG, across trial pairs 63.3% of matched MU synergy pairs were unstable, and MU synergy similarity did not correlate with muscle synergy similarity. These findings suggest a many-to-one mapping between MU synergies and muscle synergies. Muscle-level synergy stability does not necessarily imply that they are stably implemented by the same MU synergies. We propose a hierarchical control model with flexible MU synergy recruitment for achieving stable behavioral goals in different biomechanical contexts.

## Introduction

Human movement involves the coordination of many degrees of freedom spanning motor units, muscles, joints, limbs, and task-level variables. The central nervous system must therefore coordinate multiple levels of neuromotor activities for successful and efficient movement control (Latash et al. 2007; E Bizzi et al. 1991). Muscle synergy analysis aims to shed light on mechanisms of motor coordination by representing multi-muscle electromyographic (EMG) activity as a combination of a small number of time-invariant muscle weight vectors (i.e., muscle synergies) scaled by time-varying activation coefficients (Emilio Bizzi et al. 1995; E. Bizzi et al. 2008). Muscle synergy analysis has been widely used to describe the low-dimensional neuromotor organization of locomotion, reaching, posture, and hand control (Desrochers et al. 2019; Ivanenko et al. 2004; Barroso et al. 2014; Chvatal and Ting 2013). Similar muscle synergy vectors have been observed across related motor tasks, suggesting that patterns of muscle coactivation can recur across conditions and behaviors (Yarossi et al. 2022; Funato et al. 2022; Berger et al. 2020). Such stability is commonly interpreted as evidence that the nervous system reuses common coordination patterns as fundamental building blocks of movement (E. Bizzi et al. 2008; E Bizzi et al. 1991).

In the literature, muscle synergies are invariably defined with each component of the synergy vector denoting the activity balance of a whole individual muscle within the synergy, and obtained by decomposing filtered, integrated EMGs representing activities at the muscle level. But the EMG thus analyzed reflects the spatiotemporal summation of the activities of many motor units (MUs), and muscle synergy organization should ideally be grounded in MU activities. Recent studies have attempted to bridge the gap between MU organizations and muscle synergies. For instance, Tanzarella et al. (2020) showed that the first principal component extracted from MU activities could reflect the generated force (Tanzarella et al. 2020), and then found in a later study broadly similar functional organizations at the muscle and MU levels, with motor neuron synergies showing more finger-specific association with grip force (Tanzarella et al. 2021).

Indeed, the fact that each muscle synergy vector, in its usual definition, assigns a single weight to each muscle leaves open how the MUs within a muscle are partitioned to receive the input drives from the muscle synergies. The MUs within a muscle may receive identical or different activations from a motor command that activates a muscle synergy. Historically, the covariation in discharge rates among concurrently active MUs is interpreted as evidence for a common drive acting uniformly across the motor neurons innervating a muscle (De Luca 1985). Some simulation studies further implemented this idea by representing the summed synaptic input as a single excitatory drive applied uniformly across the motor neuron pool (Fuglevand et al. 1993; Yao et al. 2000). However, recent evidence further suggests that MU populations within a single muscle may not always receive a uniform common drive. For example, clusters identified from correlations in MU discharge can include only part of a muscle or span multiple muscles (Hug et al. 2023). Studies in the human quadriceps and semitendinosus reported that some vastus lateralis MUs were associated predominantly with a discharge mode linked to vastus medialis, and the proximal and distal compartments of the semitendinosus showed a relatively weak association between their estimated neural drives (Alessandro Del Vecchio et al. 2023; Sahinis et al. 2024). Furthermore, in simulations, multiple input signals could give rise to a single latent factor when distributed uniformly across motor neurons and to multiple factors when distributed heterogeneously (Dernoncourt et al. 2025). These findings suggest the existence of motor neuron synergies that transcend anatomical muscle boundaries, in that a single muscle can receive non-uniform neural inputs, potentially dividing its MU population into distinct recruitment clusters. These debates raise an important possibility: similar muscle-level synergies may arise from different MU-level coordination schemes.

We illustrate this possibility schematically in Figure 1. In one implementation, MUs are organized primarily within anatomical muscle boundaries. For example, if each muscle contains three MU partitions, these partitions may receive similar combinations of common inputs from the muscle synergies, resulting in a uniform MU organization within each muscle. We refer to this as Implementation 1, or a within-muscle MU organization scheme. Implementation 2, on the other hand, allows MU partitions within a muscle to have different activation weights, or partitions from different muscles to share the same weight when they belong to the same activation cluster. In this case, subsets of MUs from one muscle may covary more strongly with MU subsets from other muscles than with other units from the same muscle. This second possibility is consistent with recent evidence for motor neuron synergies that extend beyond individual muscles (Hug et al. 2022, 2023).

**Figure 1.**
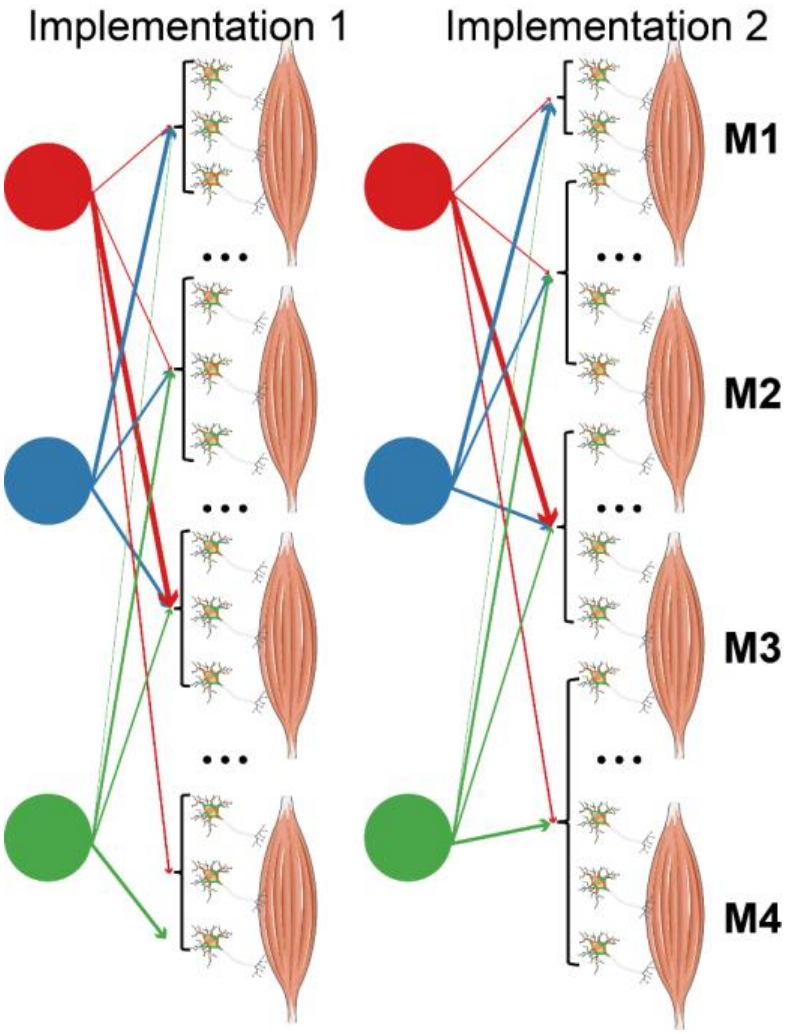
Schematic illustration of two distinct motor-unit-level implementations underlying similar muscle-level synergies Colored circles denote common synaptic input drives, arrow thickness represents input weight magnitude, and brackets indicate functional motor unit (MU) clusters across muscles M1–M4. In Implementation 1 (left, within-muscle scheme), MU clusters align strictly with individual muscles, such that all MUs within a muscle share the same set of input weights. In Implementation 2 (right, across-muscle scheme), MU clusters span across anatomical muscle boundaries: MUs within a single muscle may receive heterogeneous inputs, while MU subsets from different muscles can share common input weights.

With these alternative hypothetical implementation schemes, the same muscle-level coordination pattern (i.e., muscle synergy) observed in two different conditions or behaviors could conceivably be implemented by the same or different MU-level coordination structures. In other words, distinct MU recruitment or coordination patterns could, in principle, generate similar muscle-level synergy structures. This creates a potential ambiguity in interpreting stable muscle synergies as evidence for them being the most rudimentary units of neuromotor control. From this perspective, muscle-level synergy stability may reflect stable aggregate output from variable but coordinated MU activity patterns, without necessarily implying invariant MU-level organizations.

To examine the MU organization schemes that underpin the muscle synergies, we designed a two-stage study that combines simulations and experimental high-density EMG recordings during multi-digit pinch tasks. The overall goal is to determine whether distinct MU-level implementations can lead to the apparent recruitment of similar muscle-level synergies, and whether muscle-level synergy similarity reliably indicates MU-level synergy stability. First, we used simulations to test whether different MU organizational schemes could result in similar muscle-level synergies. Second, we tested whether the same MU-level synergy structure could give rise to different or similar muscle-level projections under different parameters. Finally, with concurrent traditional and high-density EMG recordings in healthy participants, we compared muscle-level synergy similarity and MU-level synergy similarity across task and force conditions using tracked MUs. We hypothesized that muscle-level synergies would remain relatively similar across task conditions, but that this similarity would not necessarily imply stable MU-level synergies.

## Methods

### Overview of simulation and experimental strategies

We combined simulations and experimental recordings to investigate the relationship between muscle synergies and coordination at the MU level. The simulations assessed how muscle synergies observed from simulated EMG relate to the underlying MU synergies. The experimental recordings examined whether trials with similar muscle synergies could exhibit similar or different MU synergies.

In the first simulation, we varied MU partition organization while holding the muscle synergy reference fixed. In the second, we held MU partition synergies as the ground truth and varied MU partition imbalance and synergy sparseness. For both designs, we compared muscle synergies extracted from simulated EMGs with the corresponding references. In the experimental study, we compared muscle synergies across pinch tasks and force levels. We then quantified muscle synergy and MU synergy similarities for trial pairs in which sufficient MUs could be tracked across both trials.

### MU partition model and mapping to muscle synergy weights

To construct uniform and nonuniform patterns of common inputs across many MUs using a small number of input weight vectors, we grouped the MUs within each simulated muscle into partitions. All MUs in a partition shared the same input weight vector. In our simulations, we considered *M* = 9 muscles involved in movement generation and assumed that their activities were driven by *K* = 3 common input drives. Each muscle was divided into *Q* = 3 MU partitions, each of which comprises a subset of MUs that receives the same weight vector from the K input drives. For each input drive, the vector of its input weights across all *MQ*= 27 MU partitions was defined as an *MU partition synergy*. Note that an **MU partition synergy** denotes a prespecified, block-structured distribution of upstream synaptic input weights across idealized MU subpopulations in our generative simulations, whereas an **MU synergy** (see *Motor unit synergy extraction* below) refers to an empirical co-modulation vector across individual decomposed MUs extracted via NMF from observed MU discharge rates.

We further posited the existence of a motor coordinative structure at the whole-muscle level, or *muscle synergy* (equivalent to how this term is commonly understood in the literature (Latash 2018; Turvey 2007; Andrea d’Avella et al. 2003)), so that the muscle synergies’ temporal activation coefficients represent the input drives to the MU partition synergies. Let *W*_ms_(*m*, *j*) denote the weight of muscle *m* in muscle synergy *j*, and let *W*_pus_(*m*, *q*, *j*) denote the weight of MU partition *q* in muscle *m* activated by the input drive of muscle synergy *j*, where *m* = 1, …, *M*, *q* = 1, …, *Q*, and *j* = 1, …, *K*. The muscle synergy weight of each muscle was modeled as the weighted average of the MU partition synergy weights within that muscle:

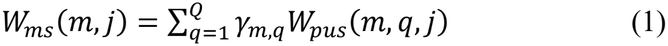

Where 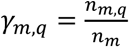 denotes the proportion of MUs in muscle *m* that belong to partition *q*, with *n_m_*_,*q*_ and *n_m_* denoting the number of MUs in that partition and the total number of MUs in muscle *m*, respectively. The proportions sum to one across all *Q* partitions, 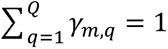. Here, we simulated 48, 80, 72, 121, 96, 100, 150, 120, and 144 MUs for each of M=9 muscles.

### Simulation of MU discharge and EMG generation

In both simulations, we used the partition-level input weights to generate MU spike trains, which were then used to synthesize the EMG signal for each muscle.

Each MU inherited the input weight vector of its assigned partition. Let *e_j_*(*t*) denote the time course of common input drive *j*. These input drive time series were generated using trapezoidal, gamma-based, and sinusoidal waveforms. For MU *u* in partition *q* of muscle *m*, we computed the net input as:

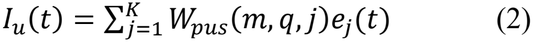

All MUs within a partition therefore received the same net input. We modelled each MU partition as a pool of MUs receiving the same net input. Using a recruitment and rate-coding model adapted from Fuglevand (Fuglevand et al. 1993), we simulated the discharge of each MU within the pool. In the original model, recruitment thresholds increase exponentially with MU rank, yielding many low-threshold MUs and relatively few high-threshold MUs.

To improve the physiological realism of the simulation, several constraints were implemented. First, MUs remained silent when the input drive did not exceed recruitment threshold. Second, minimum firing rate and maximum firing rate were set as 4 and 40 Hz, respectively (Farina and Negro 2015). Third, high-threshold motor units were assigned motor unit action potentials (MUAP) with larger amplitude (Alessandro Del Vecchio et al. 2017; Milner-Brown and Stein 1975), using physiological MUAPs extracted from a public dataset (Jiang et al. 2021). Thus, for MU *u*, the instantaneous firing rate *FR_u_*(*t*) was given as:

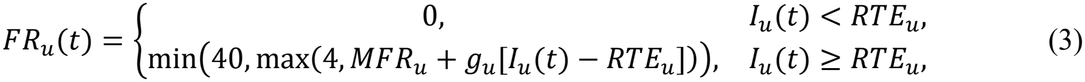

where *I_u_*(*t*) is the net excitatory input to MU *u*, *RTE_u_* is its recruitment threshold, *MFR_u_* is its minimum firing rate, and *g_u_* is the gain relating excitatory input to firing rate (Fuglevand et al. 1993). Thus, unrecruited MUs remained silent whereas the recruited MUs fired between 4 and 40 Hz.

Following the recruitment convention of Fuglevand et al. (Fuglevand et al. 1993), the first spike was placed at the first sample at which the instantaneous firing rate became positive. Subsequent interspike intervals were generated by taking the reciprocal of the discharge rate at the preceding spike and applying a random perturbation with a coefficient of variation of 0.2 (Fuglevand 1993, original paper Eq.3 and Eq.4). The resulting binary spike trains were collected in *S* ∈ {0, 1}*^T^*^×*N*^, where *T* means the number of time points and *N* is total number of MUs with *S*(:, *u*) denoting the spike train of MU *u*:

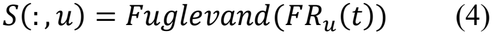

We next generated artificial EMG signals from the simulated spike trains *S*. Let *Y*(:, *u*) denote the time course of MU *u* waveform, the contribution of MU *u* to the EMG is given by convolution between motor unit action potentials (MUAP) and binary spike train:

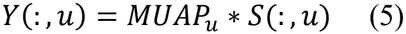

Where * denote the convolution and *MUAP_u_* is the motor unit action potential template extracted from physiological dataset of the u-th MU.

Let *n_m_* denote the number of MUs in muscle *m*, and let *N* = ∑*^M^_*m*=1_ n_m_* be the total number of MUs across all muscles. The mapping that indicates membership of MUs to muscles was represented by a binary membership matrix *P* ∈ {0,1}*^N^*^×*M*^, with *P_u_*_,*m*_=1 when MU u belonged to muscle m and *P_u_*_,*m*_ =0 otherwise. The simulated EMG matrix *X*_EMG_ ∈ ℝ*^T^*^×*M*^ was generated by summing the contributions of all MUs belonging to each muscle:

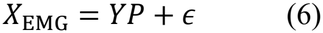

where *ε* denotes additive noise. Noise *ε* was modeled as zero-mean Gaussian noise with variance chosen to obtain a signal-to-noise ratio of 20 dB.

In summary, using the column-wise convolution operator ⊗,

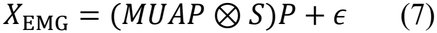

### Simulation 1: Varying MU partition organization with a fixed muscle synergy reference

In simulation 1, we tested whether two different MU partition organizations could yield EMG-derived muscle synergies similar to the same predefined reference. For each reference set, we constructed two implementations whose MU partition weights aggregated to that reference under Eq. (1).

In implementation 1, the MU partitions that received the same input weights from each input drive were constrained to cluster only within the same muscle. Thus, the partition-level input weights for the MU partitions within each muscle were identical:

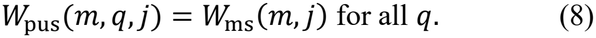

In implementation 2, MU partition clusters were allowed to span across muscle boundaries. Thus, partitions from different muscles could belong to the same cluster and receive the same input drive from each muscle synergy:

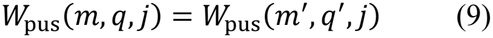

if partitions (*m*, *q*) and (*m*^′^, *q*^′^) belonged to the same cluster.

For each simulated muscle synergy set, muscle synergy weights were randomly drawn from an exponential distribution, but tuned so that each muscle synergy set had a mean sparseness value of 0.4 to 0.5, with sparseness calculated by Hoyer’s definition (Hoyer 2004), where *x* is a synergy vector and *n* is the length of the vector:

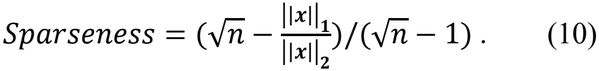

For each randomly generated muscle synergy set, we used the procedure described above in the previous section to generate simulated spike trains and synthesize EMG separately for each implementation. The spike generation - EMG synthesis – muscle synergy extraction was repeated 10 times, then averaged to avoid bias in one run for one muscle synergy set. We generated 50 reference muscle synergy sets and run the simulation for statistical analysis.

### Simulation 2: Varying MU partition sizes and synergy sparseness with a prescribed MU partition synergy reference

Simulation 1 started from a fixed set of reference muscle synergies and tested whether different MU partition synergies derived from them influenced the recoverability, through factorization of the resulting EMGs, of the original muscle synergies. In Simulation 2, we started from prescribed MU partition synergies and generated EMG from them with different simulation parameters, and then extracted muscle synergies from the simulated EMG, and asked whether the EMG-extracted muscle synergies were the ones expected from the reference MU partition synergies. Such a simulation would allow us to find out the condition that the conventional EMG-extracted muscle synergies should best reflect the structures of their presumed underlying MU partition synergies.

The simulation parameters we varied in our muscle synergy prediction test included the proportions of MUs allocated to the MU partitions of each muscle, and the sparseness of the simulated MU partition synergies. To assess the effect of the former parameter, we generated 50 sets of *W_pus_* matrices with mean sparseness between 0.4 and 0.5, which were evaluated under four levels of MU partition proportions applied to all muscles: L0 (1/3, 1/3, 1/3), L1 (0.50, 0.30, 0.20), L2 (0.65, 0.25, 0.10), and L3 (0.80, 0.15, 0.05). The total MU count in each muscle was held fixed, and the three proportions were randomly assigned to partition labels within each muscle. The EMG-extracted muscle synergies were then estimated from the MU partition synergies using Eq. (1), with the *γ_m_*_,*q*_ weights in the weighted average determined by the MU proportions of the partitions.

To assess the effect of MU partition synergy sparseness, separate sets of 50 *W_pus_* matrices were generated at target sparseness levels of 0.30, 0.40, 0.50, and 0.60. The nominal partition proportions were fixed at (0.50,0.30,0.20) for all muscles and sparseness levels.

### Participants

Twenty male participants without any history of neurological disease or hand/forearm musculoskeletal injury were recruited from the Shenzhen Institute of Advanced Technology (SIAT). All participants were right-handed. Their age was 24.2 ± 1.3 years (mean ± SD) and body mass was 68.3 ± 9.4 kg. Previous studies (Taylor et al. 2022; Lecce et al. 2024) have reported that motor unit decomposition is more challenging for EMG recordings from female participants than for those from male participants. We observed a similar trend in our pilot experiment and therefore enrolled only male participants in the present study. The study was approved by the Institutional Review Board of SIAT (protocol no. SIAT-IRB-200315-H0484). All participants provided written informed consent before the experiment. Data collection was performed in accordance with the Declaration of Helsinki and SIAT institutional guidelines.

### Experimental setup and protocol

Participants sat in front of a table with the tested hand placed in a comfortable functional posture for force production. They performed six finger-pinch tasks: index-thumb pinch, middle-thumb pinch, ring-thumb pinch, little-thumb pinch, index-middle-thumb pinch, and index-middle-ring-thumb pinch. Force was measured using a transducer (ATI F/T 9105) and digitized at 200 Hz using a DAQ device (Measurement Computing USB-201).

For each task, maximum voluntary contraction (MVC) was measured at the beginning of the session and used to define task-specific target force levels. Participants performed contractions at three target force levels: 30%, 50%, and 70% MVC. Each trial consisted of a 10-s ramp-up phase, a 10-s constant-force plateau phase, and a 10-s ramp-down phase. Participants were instructed to follow a trapezoidal target force trajectory displayed on a monitor. Real-time force feedback was provided using a custom C# program.

Each participant completed three repetitions for each task and force level, resulting in 6 × 3 × 3 = 54 trials. Tasks were blocked by force levels. A 10-s rest period was provided between trials, and additional rest was provided when necessary to minimize fatigue.

Surface EMG was recorded using two configurations. The first configuration used conventional single-channel surface EMG to record activity from superficial forearm and hand muscles. This configuration is referred to here as traditional EMG. The second configuration used high-density surface EMG to record spatial EMG activity from the palmar or dorsal forearm compartments for MU decomposition. Data from the two configurations were acquired simultaneously and synchronized.

Traditional EMG was recorded from 13 muscles: brachioradialis (BR), flexor carpi radialis (FCR), palmaris longus (PL), flexor carpi ulnaris (FCU), extensor carpi ulnaris (ECU), extensor digitorum (ED), extensor carpi radialis (ECR), abductor pollicis brevis (AP), abductor digiti minimi (ADM), first dorsal interosseous (DI I), second dorsal interosseous (DI II), third dorsal interosseous (DI III), and fourth dorsal interosseous (DI IV). High-density EMG was recorded using an 8 × 8 electrode grid with an inter-electrode distance of 8.75 mm at a sampling rate of 2048 Hz. The grid was placed over either the palmar or dorsal side of the forearm, approximately over the muscle belly of the flexor or extensor compartment. Both traditional and high-density EMG were recorded in a monopolar configuration, with a common ground electrode placed at the wrist. All data were processed offline using custom MATLAB and R scripts.

### Muscle synergy extraction and motor unit decomposition

The same preprocessing and synergy extraction procedures were applied to experimental and simulated EMG datasets for traditional EMG data. Raw EMG signals were filtered offline in MATLAB using zero-phase filters. For both traditional single-channel EMGs and high-density EMGs, Power-line noise was removed using notch filters at 50 Hz and its harmonics. The signals were then band-pass filtered between 20 and 500 Hz to reduce motion artifacts and high-frequency noise. For traditional single-channel EMGs, the filtered EMG signals were further full-wave rectified and low-pass filtered at 15 Hz to obtain EMG envelopes.

The EMG envelope of each channel was normalized to its maximum value across all tasks for each participant.

Muscle synergies were extracted using nonnegative matrix factorization (Lee and Seung 2001, 1999). The preprocessed EMG matrix of a single trial *X*_EMG_ ∈ ℝ*^T^*^×*M*^ was factorized as:

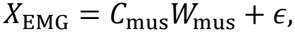

where *C*_mus_ ∈ ℝ*^T^*^×*K*^ contains the muscle synergy activation coefficients, *W*_mus_ ∈ ℝ*^K^*^×*M*^contains the muscle synergy vectors, and *ε* is the residual error. *T* denotes 30 seconds data with a sampling frequency 2048 Hz. The number of synergies *K* was determined as the smallest number for which the EMG reconstruction *R*^2^ exceeded 0.8 (Ebied et al. 2018).

Motor unit spike trains were extracted from high-density surface EMG using a blind source separation algorithm. Raw 8 × 8 high-density EMG signals were notch filtered at 50 Hz and its harmonics and band-pass filtered between 20 and 500 Hz. The filtered signals were then extended and whitened before the FastICA algorithm was applied (Negro et al. 2016; Dai and Hu 2019). Peaks in the resulting independent components were detected to estimate MU spike trains.

Decomposed MUs were retained only if their mean firing rates were between 5 and 40 Hz and their silhouette scores were greater than 0.8 (A. Del Vecchio et al. 2020; Avrillon et al. 2024). Spike trains that did not meet these quality criteria were excluded from further analysis.

### Motor unit synergy extraction

Motor unit spike trains were converted into continuous MU activity profiles before MU synergy extraction. Binary spike trains were smoothed using 4*^t^*^ℎ^-order Butterworth filter with 2.5 Hz cutoff applied to the inverse of inter-spike intervals to obtain instantaneous discharge rate profiles. The resulting MU activity matrix *X*_MU_ ∈ ℝ*^T^*^×*N*MU^ was factorized using non-negative matrix factorization:

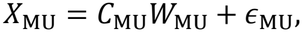

where *C*_MU_ ∈ ℝ*^T^*^×*K*MU^ contains MU synergy activation coefficients, *W*_MU_ ∈ ℝ*^K^*^MU×*N*MU^ contains MU-synergy vectors, and *ε*_MU_ is the residual. The number of MU synergies was selected using the same reconstruction criterion as for muscle synergies.

### Motor unit tracking and MU synergy comparison

To assess stability of MU synergies across trials and tasks, since the high-density EMG of the different trials would often sample different collections of MUs, and since any between-trial comparison of MU synergies would necessarily involve trials with a reasonable overlap in the decomposed MUs, before comparison we first identified the trial pairs suitable for comparison by performing MU tracking between trial pairs. All possible trial pairs were considered. A trial pair was included if at least four MUs could be tracked across the two trials, as follows. For each decomposed MU, its trial-specific MUAP was estimated from the spike-triggered average of each channel of high-density EMG, thus resulting in an 8 x 8 map of MUAPs for each trial. MU tracking across two trials was then performed using the two-dimensional spatial correlation coefficient between the MUAP maps of the two trials. Two MUs from different trials were considered to be the same MU if their MUAP correlation exceeded 0.6 (Dernoncourt et al. 2025; Alessandro Del Vecchio et al. 2019). When multiple candidate matches exceeded this threshold, one-to-one MU matching was enforced by retaining the match with the highest correlation.

For each trial, MU synergies were extracted from all decomposed MUs. Then, for every trial pair selected via MU tracking, we retained only the synergy weights corresponding to the MUs tracked in both trials. Similarity of the MU synergies between trial pairs was quantified using scalar product between matched synergy vectors. Synergies across trials were matched by maximizing the total similarity across synergy pairs. Between-trial similarity of muscle synergies was similarly evaluated, so that any potential relationship between MU synergy similarity and muscle synergy similarity could be analyzed across trial pairs.

### Assignment of MU synergies to muscle synergies

For the trial pairs selected for synergy similarity analysis (see the section above), because the decomposed MU synergies may or may not contribute to the activities of the extracted muscle synergies, additional physiologically plausible and data-driven criteria were used to establish potential correspondence between an MU synergy and a muscle synergy.

First, each decomposed MU was assigned a putative muscle identity based on the alignment between the muscles suggested by the spatial distribution of the MU’s MUAP over the high-density EMG grid, and spike-triggered averages of traditional EMG channels derived from the MU’s spikes. For example, an MU with maximal MUAP amplitude on the radial dorsal side of the grid was considered a candidate MU of the extensor carpi radialis. This assignment was then further corroborated by computing spike-triggered averages from traditional EMG channels and identifying the muscle channel with the largest MUAP response. For an MU synergy to be matched to a muscle synergy, the muscles of the active MU components must be consistent with the active muscles in the muscle synergy.

Second, for an MU synergy-muscle synergy correspondence to be established, the activation timing of the MU synergy was required to be consistent with the activation timing of the corresponding muscle synergy. Because traditional EMG activity reflects the spatiotemporal summation of the activities of multiple MUs, MU synergy activation was treated as a potential subcomponent of muscle synergy activation. Therefore, MU synergy activation was required to occur within the active periods of its corresponding muscle synergy. The active period was defined as the interval between the first of at least one second consecutive time points with activation above 10% of its maximum value and the first of at least 1 second subsequent consecutive time points with activation below this threshold. Trial pairs were excluded from similarity analysis if, for any one or both trials, none of the MU synergies could be matched to a muscle synergy according to the two criteria above.

### Statistics

All statistical analyses were performed using custom MATLAB and R scripts. For analyses of both the simulated and experimental data sets, synergy similarity values were reported as mean ± SD. Data normality was assessed using the Shapiro–Wilk test. If the normality assumption was violated, values were additionally reported as median (Q1–Q3). For paired comparisons, normally distributed data were evaluated using paired Student’s *t* -tests whereas non-normally distributed data were evaluated using Wilcoxon signed-rank tests. For independent comparisons, unpaired Student’s *t*-tests or Wilcoxon rank-sum tests were used, as appropriate. Statistical significance was defined as *p* < 0.05.

## Results

### The same muscle synergy can arise from distinct MU synergy implementations

We first performed a simulation study to test whether distinct MU synergy implementations of a set of predefined muscle synergies specified at the whole muscle level would influence the recoverability of the original muscle synergies from the EMGs. A negative result from such a simulation would imply that identical experimental muscle synergies observed in two different conditions or tasks do not necessarily imply that they are implemented by the same MU partition synergies. The set of predefined muscle synergies simulated here can be thought of as motor primitives at whole muscle level employed by the motor system for executing a motor plan (Fig. 2a) ((E. Bizzi et al. 2008; Cheung and Seki 2021)). The two MU-based implementations differed in how the MUs were organized across muscles. In implementation 1 (Fig. 2b), MUs within each muscle were treated as a uniform functional cluster that received the same input drives, whereas in implementation 2 (Fig. 2c), Mus from different muscles could be assigned to the same functional cluster. But in both, the weighted average of the vector weights of an MU partition synergy within each muscle always equaled to the weight of that muscle in the muscle synergy being implemented (Eq. (1)). Simulated EMGs were then generated from the MU partition synergies of each implementation. Muscle synergies were extracted from the simulated EMGs and compared with their predefined reference.

**Figure 2.**
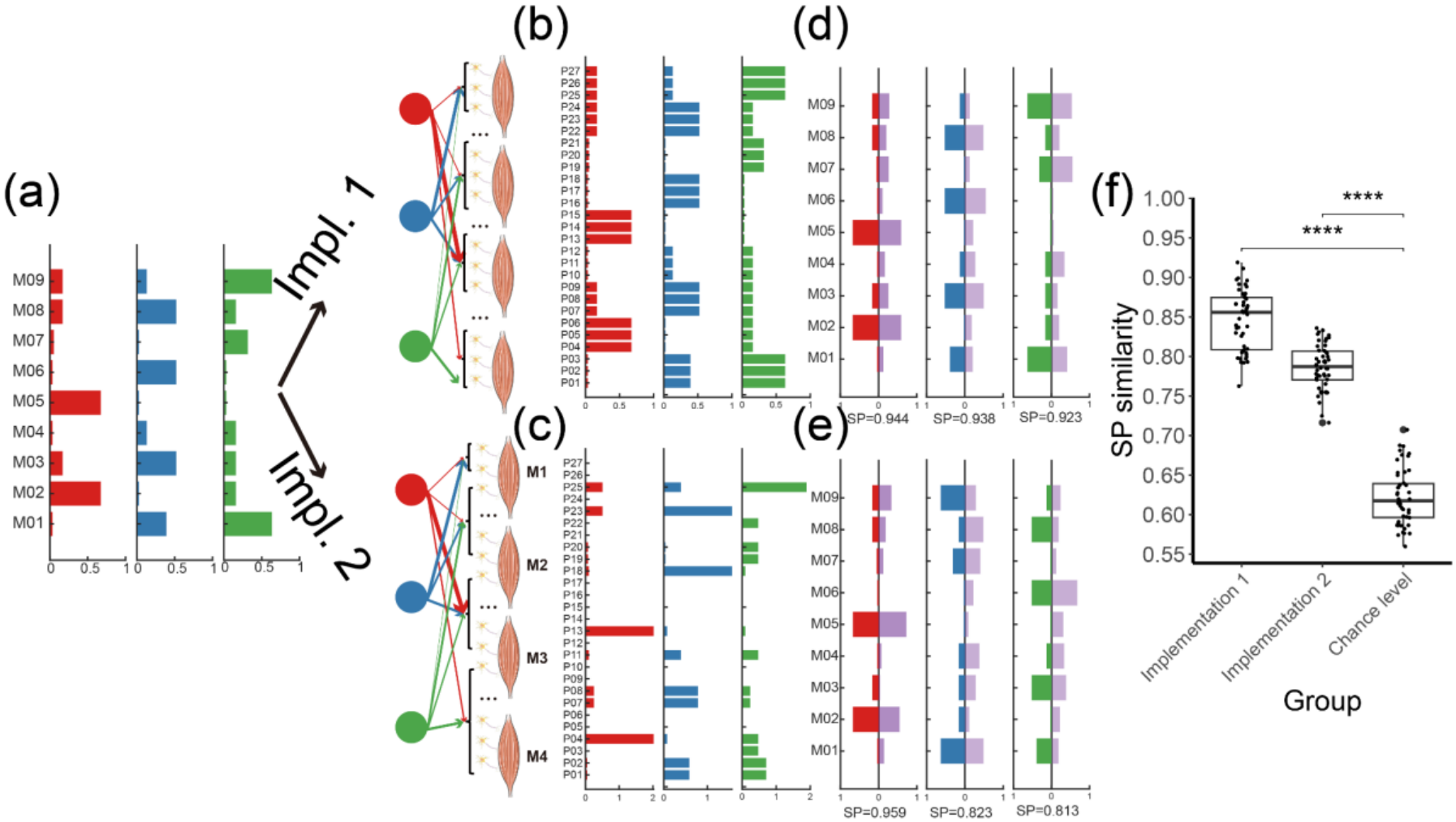
Different implementations of motor unit partition synergy and its influence on muscle synergy recoverability (a) : An example of common reference muscle synergy for two different motor unit partition synergy implementations. (b) : Motor unit partition synergy implementation 1 is characterized as uniform input across partitions within one muscle, i.e., the weights of every three partitions receive the same level input drives, for example P01 equals P02 and P03. (c): Motor unit partition synergy implementation 2 is characterized as non-uniform input across partitions within one muscle, motor unit partitions could be clustered across muscle. For example, P01 equals P02, but not P03. (d): An example comparison between extracted muscle synergy (purple) under implementation 1 settings and common reference (colored). Scalar product values for three pairs of synergy vector were 0.944, 0.938, 0.923, respectively. (e) An example comparison between extracted muscle synergy (purple) under implementation 2 settings and common reference (colored). Scalar product values for three pairs of synergy vector were 0.959, 0.823, 0.813, respectively. (f) We generated 50 sets of muscle synergies, each serving as a common reference. For each set, we repeated the simulation 10 times and averaged the resulting scalar-product similarities. Panel f shows the statistical comparison across the 50 sets. Mean similarity was 0.847 ± 0.038 for Implementation 1 and 0.787 ± 0.028 for Implementation 2. Both implementations yielded similarities significantly above chance (p < 0.001).

In the example shown in Fig. 2d, the scalar product similarities between the three extracted muscle synergies and their corresponding reference synergies were 0.944, 0.938, and 0.923 for implementation 1, respectively. Implementation 2 also produced above-chance similarities with the reference synergies, with scalar product values of 0.959, 0.823, and 0.813 (Fig. 2e). These similarly high similarities indicate that the predefined muscle synergy reference could be recovered quite well under both implementations using the extraction approach applied here. To assess robustness, we generated 50 random reference muscle synergy sets and repeated the simulation and comparison procedure for each set. As shown in Fig. 2f, the chance level similarity, defined as the similarity between the predefined muscle synergy reference and its shuffled counterpart where elements were randomly permuted across muscles and synergies, was 0.623 ± 0.035 (mean ± SD). The mean similarities to the predefined reference were 0.847 ± 0.038 for implementation 1 and 0.787 ± 0.028 for implementation 2. Paired *t* -tests showed that similarity to the predefined reference was significantly higher than chance for both implementation 1 (*N* = 50, *t*_49_ = 30.341, *p* = 1 × 10^−33^, *d* = 4.291) and implementation 2 (*N* = 50, *t*_49_ = 27.419, *p* = 1 × 10^−31^, *d* = 3.878). These results indicate that, under the present simulation assumptions, distinct MU organizational schemes of the same muscle synergy should have little impact on the synergy’s recoverability.

### Muscle synergies extracted from EMG consistently approximate projections of sparse MU synergies across partition size imbalances

The previous simulation assumes that movement is executed by MU-based implementations of muscle synergies represented at whole muscle level. But it is also possible that in the human motor system, all neuromotor computations are performed only with MU-based representations without any involvement of whole muscle-level representations. This latter scenario, if true, begs the question of to what extent conventional muscle synergies factorized from EMGs reflect the structure of their underlying MU partition synergies, and under what conditions this reflection may be the best. We address this question in the second simulation by estimating the EMG-extracted muscle synergies directly from the simulated MU partition synergies, set at different sparseness levels, while varying the size proportions of the MU partitions within each muscle for every set of MU partition synergy. Our goal is to find out at what MU partition proportion, and at which sparseness level of the MU partition synergies, we can best estimate the EMG-extracted muscle synergies directly from the original MU partition synergies with an MU-size-weighted average of the MU partition synergy weights for each muscle (Eq. (1)).

With the above goals, in this simulation the common reference was therefore defined at the MU partition synergy level. This allowed us to examine whether the same MU partition synergies could result in similar or different direct estimates of EMG-extracted muscle synergies under different MU partition proportions and MU partition synergy sparseness. Figure 3a shows an example of a set of simulated MU partition synergies (*W_pus_*), with comparisons of the EMG-extracted (purple bars) and direct estimates of the muscle synergies (red, blue, and green bars for 3 synergies) at four levels of MU partition size imbalance (L0 to L3, with L3 being the most imbalanced) shown in Figure 3b. In this example, the mean scalar products across the three matched pairs were 0.822 at L0 (one-third each), 0.865 at L1 (50%/30%/20%), 0.828 at L2 (65%/25%/10%), and 0.783 at L3 (80%/15%/5%). Across all 50 *W_pus_* matrices, the resulting mean ± SD values for L0 to L3 were 0.824 ± 0.030, 0.820 ± 0.036, 0.812 ± 0.043, and 0.803 ± 0.049, respectively (Fig. 3c). These similarity values exceeded baseline values from shuffled vectors at all four levels (p <0.0001). Interestingly, similarity was the highest when the MU partitions of the muscles were equal in MU numbers (L0), and lowest when the MU partitions were the most imbalanced in size.

**Figure 3.**
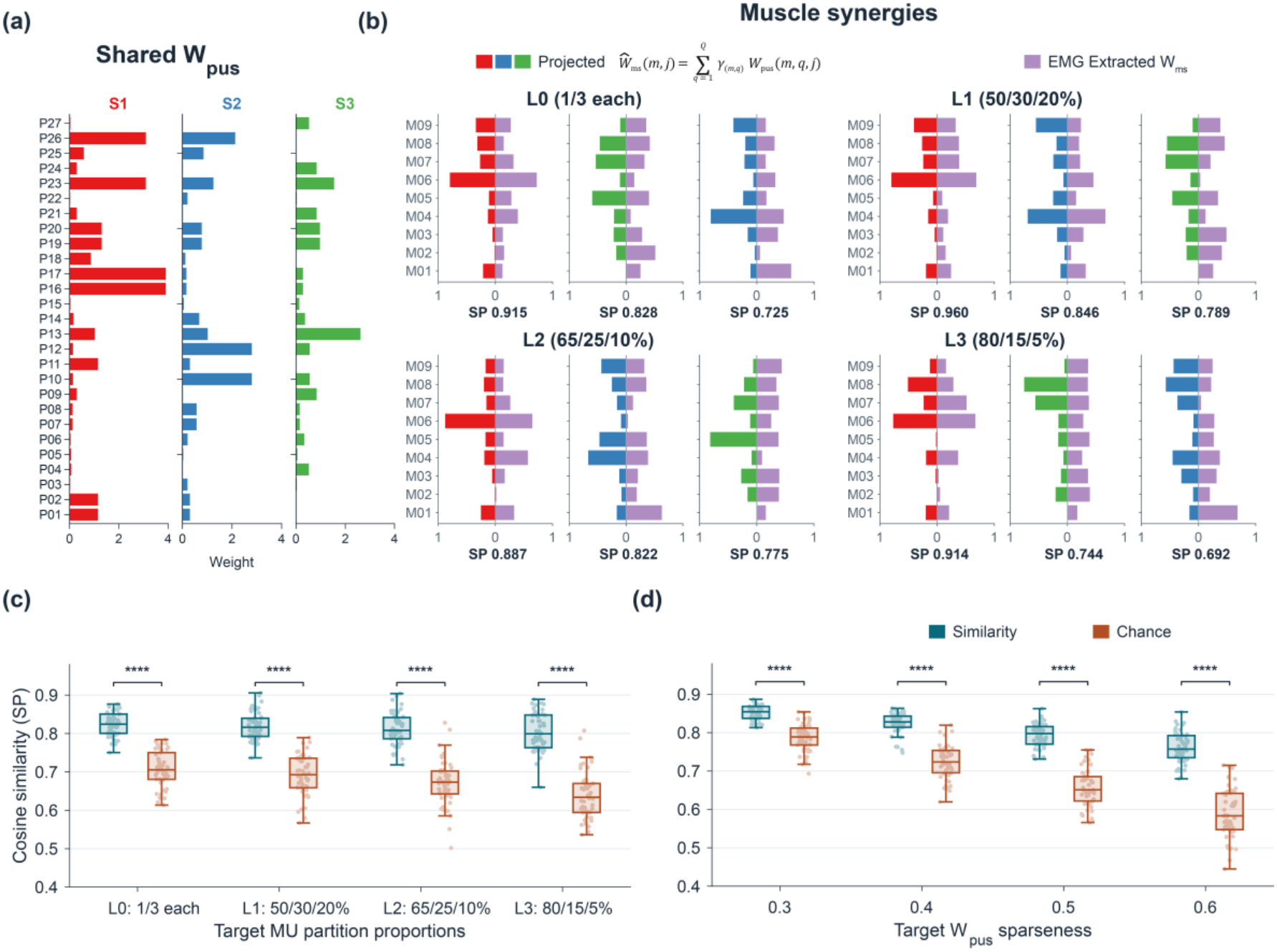
Muscle synergies extracted from EMGs resemble vectors aggregated from MU partition synergies under equation 1. (a): An example of common reference motor unit partition synergies. (b): Comparison of projected (left) and EMG-extracted (right) muscle synergy weights for the same *W_pus_* matrix. The four target MU partition proportions were equal thirds (L0), 50%/30%/20% (L1), 65%/25%/10% (L2), and 80%/15%/5% (L3). Projected synergies retain the S1–S3 colors from panel a, and extracted synergies are shown in purple. Within each condition, matched pairs are ordered by decreasing scalar product (SP). (c): Recovery scores and permutation baselines across the same 50 *W_pus_* matrices evaluated at each level of partition imbalance. **** indicates p<0.0001 for two-sided paired Wilcoxon signed-rank test. (d) Corresponding comparisons for 50 matrices at each target MU synergy sparseness level (0.30–0.60). Each point represents the mean score across ten EMG realizations or ten permutations for one matrix. Permutations shuffled all entries of the muscle-level projection. **** indicates p<0.0001 for two-sided paired Wilcoxon signed-rank test.

We also evaluated the influence of MU partition synergy sparseness on the accuracy of the extracted muscle synergies. As MU synergy sparseness decreased from 0.60 to 0.30, mean similarity between the EMG-extracted and MU partition synergy-estimated muscle synergies increased from 0.762 to 0.851 while the values’ corresponding baseline increased from 0.589 to 0.787 (Fig. 3d). The mean advantage over baseline consequently narrowed from 0.172 to 0.065. Thus, as the sparseness of the MU partition synergies decreases, the ability of the EMG-extracted muscle synergies to reflect their underlying MU partition synergies becomes weaker.

Finally, to examine how physiological MUAP scaling affects macro-scale muscle synergy recovery in our biophysical EMG model, we compared threshold-ordered MUAP amplitude assignment against random MUAP assignment across 50 simulation sets (Supplementary Fig. S1). Recoverability remained well above chance in both conditions and was modestly higher under threshold-ordered assignment (0.78 ± 0.04 vs. 0.76 ± 0.04, *t*_97.9_ = 2.403, *p* = 0.018), indicating that physiological size-dependent MUAP weighting supports—rather than distorts—the emergence of consistent EMG-derived muscle synergies from heterogeneous MU pools.

### Muscle synergies are similar across tasks and force levels in healthy adults

With the simulation results, we proceeded to evaluate to what extent they could be validated in experimental data by simultaneously collecting traditional surface EMG and high-density EMG from neurologically intact adults during different task conditions (Fig. 4a). This data should permit us to identify both the task-specific whole muscle-level muscle synergies and MU synergies, and then to examine their relationships. We first examined the level of consistency of muscle synergies across tasks. An example of a task-by-task muscle synergy similarity matrix across the 18 task conditions (from 6 pinch tasks, each performed at 3 force levels) of a subject (HS16) is shown in Fig. 4b. For each task pair, mean vector similarity was computed as the average scalar product similarity across matched synergy vectors. The maximum mean vector similarity was 0.983, observed between task 13 (index–middle finger pinch at 30% MVC) and task 14 (index–middle finger pinch at 50% MVC). The minimum mean vector similarity was 0.657, observed between task 2 (index finger pinch at 50% MVC) and task 9 (ring finger pinch at 70% MVC). The median mean vector similarity across task pairs was 0.835. In this representative subject, despite variability across task pairs, muscle synergy vectors were generally similar across tasks and force levels.

**Figure 4.**
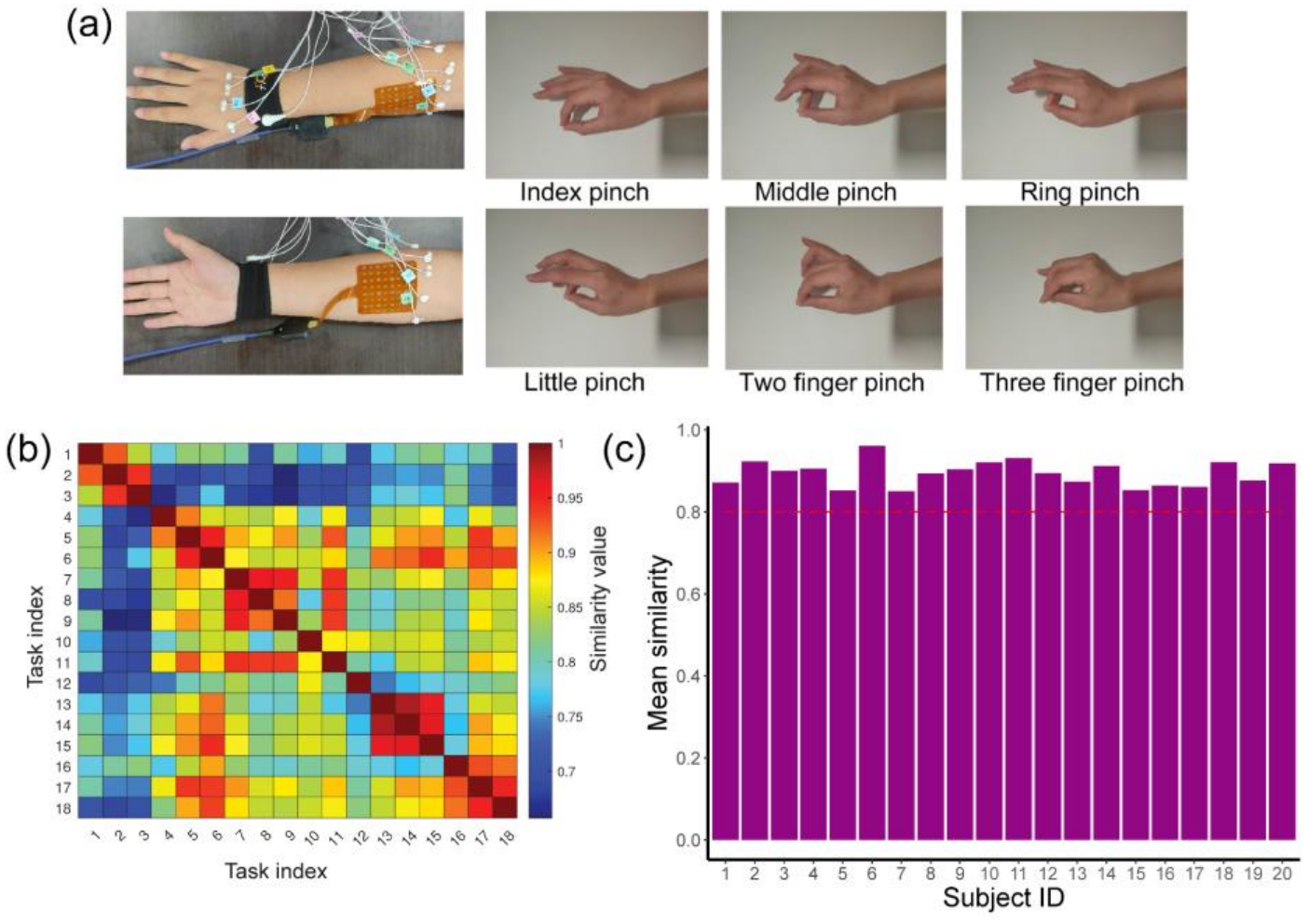
Experimental setup and muscle synergy similarities (a): Subjects are instructed to perform six pinch tasks under 30%, 50%, 70% maximum voluntary contraction (MVC). These tasks are encoded as 1 – 18. High-density EMG grid was placed either on palmar side or dorsal side of the forearm. (b) Muscle synergy pairwise similarities across 18 tasks in HS16. Scalar product similarities range from 0.657 to 0.983. (c) Mean of the muscle synergy similarity in twenty subjects is 0.895 ± 0.031 (mean±sd).

Figure 4c summarizes the across-task mean vector similarity for each subject. Across subjects, the mean vector similarity was 0.895 ± 0.031, suggesting that muscle synergy vector patterns were largely preserved across tasks and force levels, consistent with results from prior studies ((A. d’Avella et al. 2006; Cheung et al. 2009)). These results indicate that healthy subjects show consistently high similarity in muscle synergy vectors across the tested pinch tasks and force levels.

### MU tracking across tasks for downstream MU synergy analysis

We proceeded to analyze the high-density EMG signals (hd-EMG) by decomposing them into motor unit activities using a blind source separation algorithm (see Table 1 for the number of MUs decomposed in each subject). Each subject performed 6 pinch task types, each at 3 force levels, and with 3 repetitions per task condition, thus resulting in 6×3×3 = 54 trials per subject. The number of decomposed MUs varied substantially across subjects. For instance, subject HS16 had the highest decomposition yield, with 10.33 ± 4.14 MUs identified per trial, whereas subject HS18 had the lowest, with only 0.87 ± 0.89 MUs identified per trial.

**Table 1:** Number of motor units decomposed from 20 subjects.

| Subject | Number of trials | Number of MU (mean±std.) | Number of MU (median [Q1-Q3]) | Number of MU (Range) |
|---|---|---|---|---|
| 1 | 54 | 5.57 ± 2.26 | 5.00 [4.00–6.00] | 2–14 |
| 2 | 54 | 2.57 ± 1.92 | 2.00 [1.00–4.00] | 0–8 |
| 3 | 54 | 3.85 ± 2.07 | 4.00 [2.00–5.00] | 0–9 |
| 4 | 54 | 6.57 ± 3.00 | 7.00 [5.00–9.00] | 0–13 |
| 5 | 54 | 1.39 ± 1.07 | 1.00 [1.00–2.00] | 0–4 |
| 6 | 54 | 3.26 ± 2.20 | 3.00 [1.00–5.00] | 0–9 |
| 7 | 54 | 3.69 ± 1.84 | 4.00 [2.00–5.00] | 0–8 |
| 8 | 54 | 5.33 ± 3.50 | 5.00 [3.00–7.00] | 0–14 |
| 9 | 54 | 2.02 ± 1.73 | 2.00 [1.00–2.00] | 0–7 |
| 10 | 54 | 2.33 ± 1.91 | 2.00 [1.00–3.00] | 0–9 |
| 11 | 54 | 1.02 ± 0.92 | 1.00 [0.00–2.00] | 0–3 |
| 12 | 54 | 1.76 ± 1.32 | 2.00 [1.00–3.00] | 0–5 |
| 13 | 54 | 0.98 ± 0.71 | 1.00 [1.00–1.00] | 0–3 |
| 14 | 54 | 3.59 ± 2.01 | 3.00 [2.00–5.00] | 0–10 |
| 15 | 54 | 5.37 ± 3.12 | 5.00 [3.00–7.00] | 0–13 |
| 16 | 54 | 10.33 ± 4.14 | 10.00 [7.00–14.00] | 4–18 |
| 17 | 54 | 2.69 ± 2.23 | 2.00 [1.00–4.00] | 0–8 |
| 18 | 54 | 0.87 ± 0.89 | 1.00 [0.00–1.00] | 0–3 |
| 19 | 54 | 3.93 ± 2.81 | 3.00 [2.00–6.00] | 0–11 |
| 20 | 54 | 2.19 ± 1.53 | 2.00 [1.00–3.00] | 0–6 |

For each decomposed MU, the motor unit action potential (MUAP) was estimated on the hd-EMG grid using spike-triggered averaging, so that common MUs between pairs of trials could then be identified based on the two-dimensional correlation coefficient between their MUAP maps. Table 2 shows the number of valid trial pairs for which at least 4 common MUs could be tracked. Fifteen subjects had at least one valid trial pair. However, 10 of the subjects had too few valid trial pairs for reliable subject-level synergy similarity analysis (subjects HS02, 03, 06, 07, 09, 10, 14, 15, 17, and 20, having 2, 16, 6, 12, 3, 4, 3, 4, 9, and 1 valid trial pairs, respectively). They were hence excluded from downstream analyses.

**Table 2:** Number of trial pairs that have at least 4 tracked motor units.

| Subject | Count | Number of MUs<br>(Mean±SD) | Number of MUs<br>(median [Q1-Q3]) |
|---|---|---|---|
| 1 | 115 | 4.37±0.67 | 4(4–5) |
| 2 | 2 | 4.00±0.00 | 4(4–4) |
| 3 | 16 | 4.38±0.50 | 4(4–5) |
| 4 | 195 | 4.72±0.99 | 4(4–5) |
| 6 | 6 | 4.00±0.00 | 4(4–4) |
| 7 | 12 | 4.17±0.58 | 4(4–4) |
| 8 | 42 | 4.55±1.06 | 4(4–5) |
| 9 | 3 | 4.00±0.00 | 4(4–4) |
| 10 | 4 | 4.50±1.00 | 4(4–4.5) |
| 14 | 3 | 4.00±0.00 | 4(4–4) |
| 15 | 4 | 4.00±0.00 | 4(4–4) |
| 16 | 81 | 4.83±1.00 | 5(4–5) |
| 17 | 9 | 4.22±0.44 | 4(4–4) |
| 19 | 79 | 4.87±1.08 | 4(4–5) |
| 20 | 1 | 4.00 | 4(4–4) |

The downstream MU synergy similarity analysis was therefore performed in the 5 subjects with sufficient valid trial pairs (HS01, 04, 08, 16, and 19). To allow subsequent direct comparison between MU synergy similarity and muscle synergy similarity, the corresponding muscle synergy analysis was also performed only on the traditional EMGs of these subjects.

### MU synergies vary across tasks despite similar muscle synergies

MU synergies were extracted from the smoothed discharge rate of decomposed MUs using non-negative matrix factorization. Figure 5 shows representative examples of experimental MU synergies from subject HS01 (red bars). The MU synergies identified were either stable or unstable across tasks, despite these tasks having highly similar muscle synergies (purple bars). We defined a matched MU synergy pair from two different tasks as stable when its similarity was >0.9. Figures 5a–5c show an example of a set of 2 stable MU synergies from a trial pair consisting of task 2, index pinch at 50% MVC, repetition 1 (Fig. 5a), and task 15, index–middle finger pinch at 70% MVC, repetition 1 (Fig. 5b).

**Figure 5.**
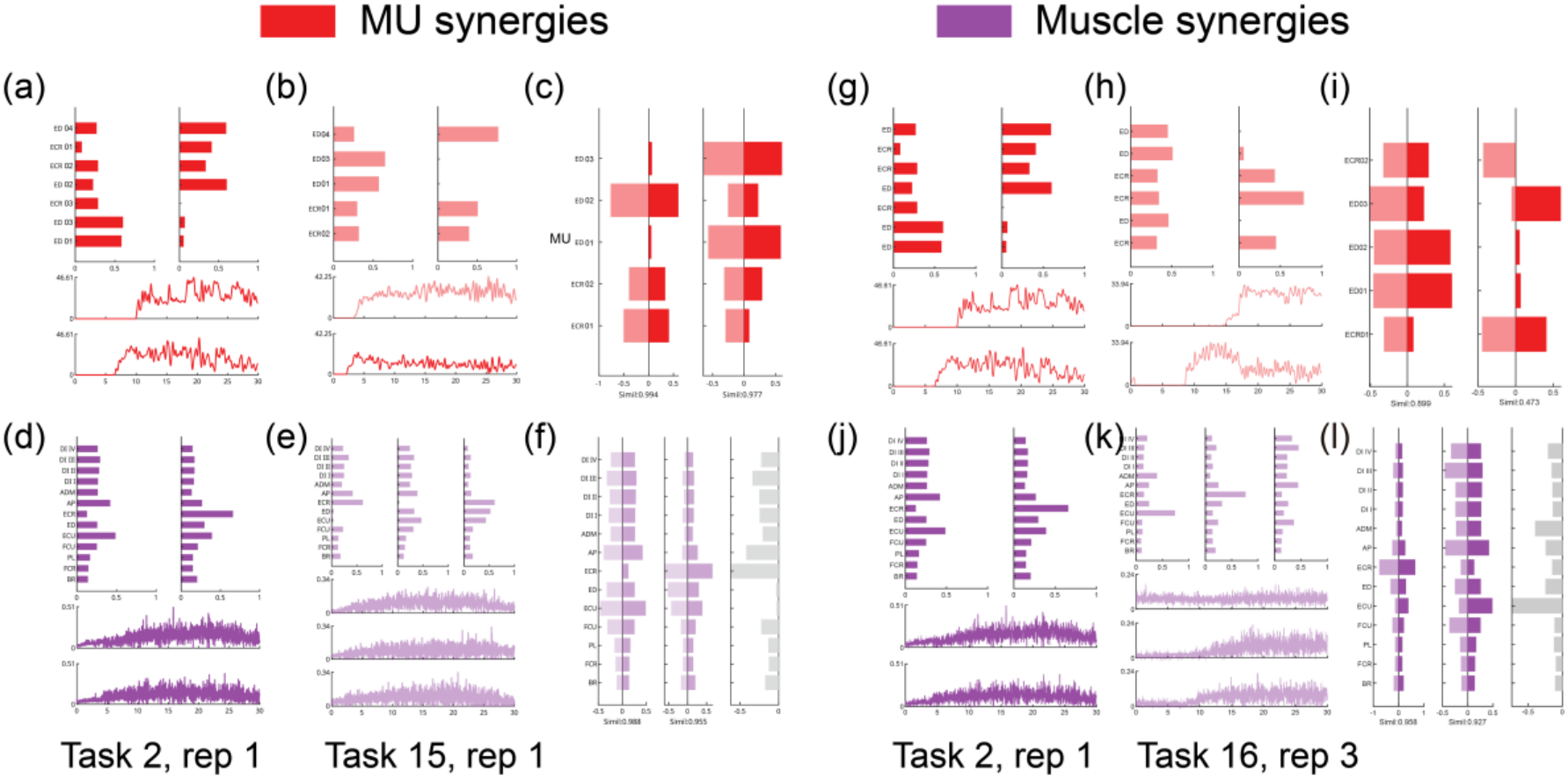
Example of similar motor unit synergies and dissimilar motor unit synergies when muscle synergies are similar (a): Motor unit synergies extracted from task 2, repetition 1. (b) Motor unit synergies extracted from task 15, repetition 1. (c) Motor unit synergy comparison between panel a and b. Scalar-product similarities are 0.994 and 0.977. (d) Muscle synergies extracted from task 2, repetition 1. (e) Muscle synergies extracted from task 15, repetition 1. (f) Muscle synergy comparison between panel d and e, the similarity values are 0.988 and 0.955. (g) and (j): motor unit synergies and muscle synergies extracted from task 2 repetition 1. (h) and (k): motor unit synergies and muscle synergies extracted from task 16 repetition 3. (i) Motor unit synergy comparison between panel g and h, the similarity values are 0.899 and 0.473. (l) Muscle synergy comparison between panel j and k, the similarity values are 0.958 and 0.927.

For this trial pair, the EMG data from the first trial were reconstructed using two muscle synergies, with reconstruction *R*^2^ = 0.801 (Fig. 5d). The EMG data from the second trial were reconstructed using three muscle synergies, with reconstruction *R*^2^ = 0.795 (Fig. 5e). Because the first trial contained two muscle synergies, these two synergies were matched to their closest counterparts among the three synergies from the second trial. The best-matching muscle synergy similarities were 0.988 and 0.955, indicating highly similar muscle-level synergy structure between the two trials. At the MU level, two synergies were sufficient to reconstruct the MU activity in both trials, with reconstruction *R*^2^ = 0.888 and *R*^2^ = 0.912, respectively (Fig. 5a, b). The best-matching MU synergy similarities were 0.994 and 0.977, respectively (Fig. 5c), indicating stable MU synergies across this trial pair.

As a contrast, Fig. 5g–5i show an example of a set of unstable MU synergies. For this trial pair (task 2, index pinch at 50% MVC, repetition 1, and task 16, index–middle-ring finger pinch at 30% MVC, repetition 3), EMG of the two trials were reconstructed using two muscle synergies (*R*^2^ = 0.801) and three muscle synergies (*R*^2^ = 0.822), respectively. The best-matching muscle synergy similarities were 0.958 and 0.927 (Fig. 5l), again indicating high similarity at the muscle level. However, at the MU level, the best-matching MU synergy similarities were 0.899 and 0.473 (Fig. 5i), despite reconstruction *R*^2^ = 0.888 and *R*^2^ = 0.923 for the two trials, respectively (Fig. 5g, h).

Across all matched MU synergy pairs from the 5 analyzable subjects, 36.72% exceeded the stability threshold of 0.9, whereas 63.28% did not. Because these instances were pooled across subject and trial pairs, this percentage should be interpreted descriptively. Thus, the results illustrate that MU synergy structure can differ substantially across tasks even when the corresponding muscle synergy structure remains highly similar.

### Stable MU synergies give rise to stable muscle synergies in some subjects

We next examined systematically the relationship between MU synergy similarity and muscle synergy similarity across all trial pairs of the 5 subjects analyzed. Figure 6a shows the direct relationship between these two similarity measures across all valid trial pairs. Across subjects, MU synergy similarity (average across all matched synergy pairs in the trial pair) was not significantly correlated with muscle synergy similarity (average across all matched pairs) (*R* = 0.0023, *p* = 0.97). Interestingly, any high muscle synergy similarity level (e.g., 0.9) was associated with a broad range of MU synergy similarity (∼0.4 to 0.95).

**Figure 6.**
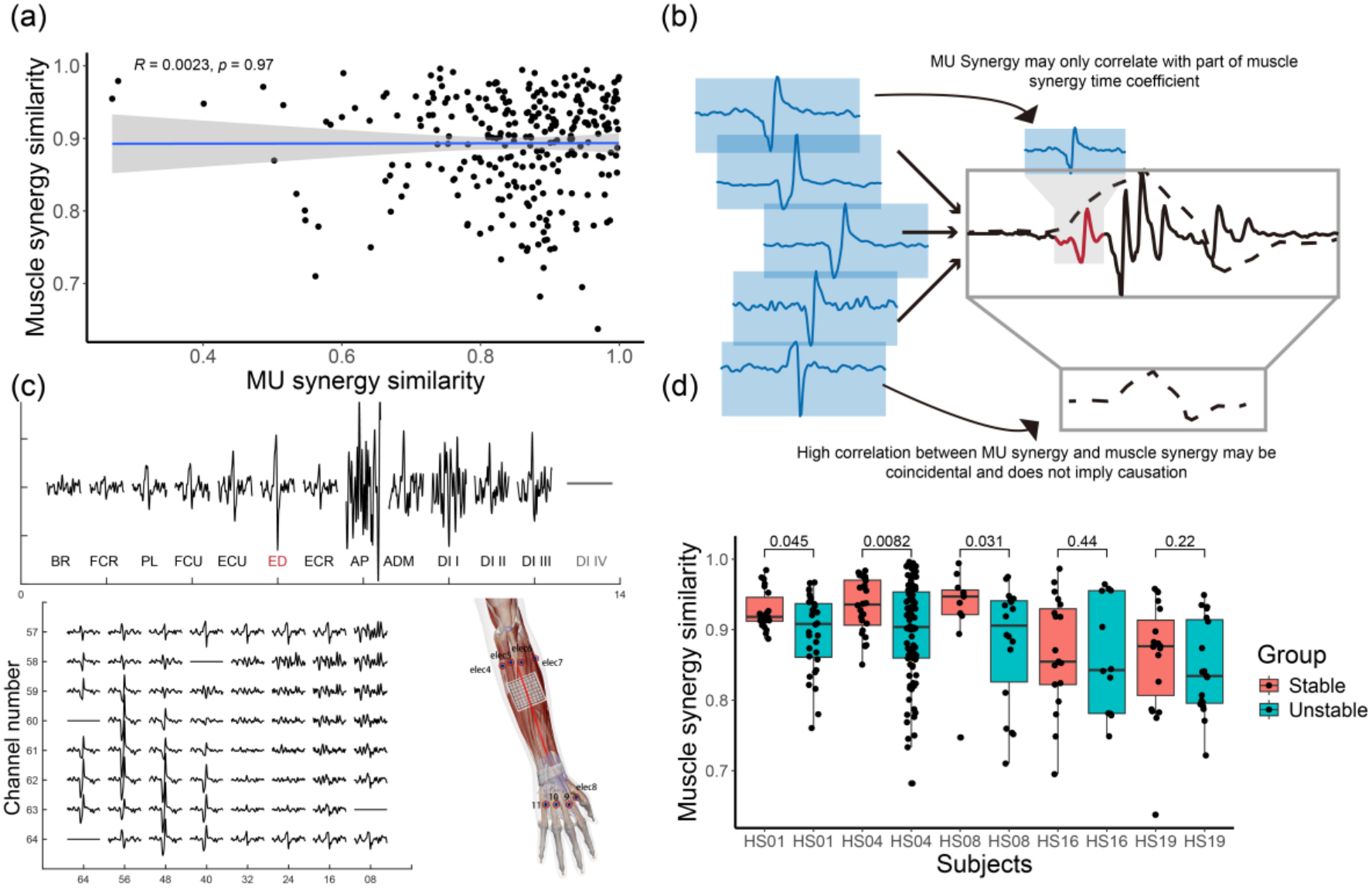
Higher motor unit synergy similarities produce higher muscle synergy similarities (a): When motor unit synergy similarities were directly correlated with muscle synergy similarities, no significant correlation was found (R=0.0023, p=0.97). (b) Motor units may or may not correlate with EMGs/muscle synergy time coefficients even when they contribute to EMGs. (c) Spike-triggered average was used to assign muscle identity of the motor units. Additionally, the spatial location of the MU was also used to assign muscle identity. (d) Trial pairs whose average motor unit synergy similarity that exceeds 0.9 were classified as stable. When comparing muscle synergy similarities between stable and unstable groups, three subjects show significant differences (Wilcoxon rank sum test, HS01, n1=22, n2=32, W=449, p = 0.045, HS04, n1=28, n2=94, W=1711, p=0.008. HS08, n1=11, n2=18, W=141, p=0.031. HS16, n1=19, n2=12, W=118, p=0.444. HS19, n1=19, n2=19, W=208, p=0.215).

Above, we performed correlation on average similarity values (Fig. 6a) and therefore did not consider the similarity of individual MU synergy pairs and their corresponding muscle synergy pairs. To uncover any potential similarity relationship between individual MU synergy pairs and muscle synergy pairs, we first established correspondence between an MU synergy and a muscle synergy in a trial, as follows. An MU synergy was considered to be related to a muscle synergy only if the pair satisfied two criteria. First, the MUs assigned to the MU synergy had to originate from muscles with high weights in the corresponding muscle synergy. The muscle identity of each MU was assigned using spike-triggered averaging of traditional EMG signals and was further verified based on the spatial location of the MU action potential on the hd-EMG grid (Fig. 6c). Second, the MU synergy activation coefficient had to temporally completely overlap with the corresponding muscle synergy activation coefficient (Fig. 6b). Any MU-muscle synergy pairs that did not satisfy these criteria were classified as unrelated and excluded from consideration in downstream analysis.

After excluding the unrelated pairs, the MU synergies associated with the remaining MU-muscle synergy pairs were compared across trial pairs, and then divided into stable and unstable MU synergy pairs based on their inter-trial similarity (stable group, similarity >0.9, unstable group ≤0.9). For every MU synergy pair, similarity between their corresponding muscle synergies was calculated, so that the muscle synergy similarities associated with the stable and unstable MU synergies could be compared for each subject. As shown in Fig. 6d, the stable MU synergy group showed significantly higher muscle synergy similarity than the unstable MU synergy group only in 3 of 5 subjects: HS01 (*n*_1_ = 22, *n*_2_ = 32, 0.927 ± 0.028 *vs*. 0.895 ± 0.055. *W* = 449, *p* = 0.045), HS04 (*n*_1_ = 28, *n*_2_ = 94, 0.933 ± 0.039 *vs*. 0.897 ± 0.069. *W* = 1711, *p* = 0.008), and HS08 (*n*_1_ = 11, *n*_2_ = 18,0.928 ± 0.066 *vs*. 0.879 ± 0.085. *W* = 141, *p* = 0.031) (Wilcoxon rank-sum test). This difference was not significant in HS16 (*n*_1_ = 19, *n*_2_ = 12, 0.867 ± 0.079 *vs*. 0.862 ± 0.082. *W* = 118, *p* = 0.444) and HS19 (*n*_1_ = 19, *n*_2_ = 19, 0.861 ± 0.081 *vs*. 0.845 ± 0.067. *W* = 208, *p* = 0.215). These results suggest that stable MU synergies are associated with higher muscle synergy similarity in some, but not all, subjects.

## Discussion

This study examines whether similarity in muscle-level synergies necessarily reflects similarity in the underlying MU-level organization. In our simulations, distinct MU-level implementations of muscle synergies did not influence the recoverability of the muscle synergies from the EMGs (Fig. 2). In the experimental data, muscle synergy vectors were generally similar across pinch tasks and force levels (Fig. 4), whereas MU synergy similarity was more variable across valid trial pairs (Fig. 5). Moreover, stable MU synergies were associated with higher muscle synergy similarities only in a subset of subjects (Fig. 6). Together, these findings suggest that muscle-level synergy similarity does not uniquely determine the underlying MU-level synergy structure.

A central implication of the present findings is that the mapping from MU-level synergies to muscle-level synergies is not one-to-one. Muscle-level EMG represents the aggregate activity of many MUs, and synergy extraction further compresses this activity into a low-dimensional representation. As a result, similar muscle synergy vectors can be compatible with different patterns of MU recruitment or MU grouping. The simulation result demonstrates this ambiguity explicitly: two distinct MU partition structures could in principle generate similar muscle-level synergies. Thus, muscle-level synergy similarity should be interpreted as evidence for similarity in aggregate muscle coordination, but not necessarily as evidence for identical MU-level implementations.

Consistent with previous muscle synergy studies, muscle synergy vectors were largely preserved across the tested pinch tasks and force levels (Yarossi et al. 2022; Ajiboye and Weir 2009; Jarrassé et al. 2014). This suggests that, at the muscle level, healthy participants used broadly similar coordination patterns across related digit-force tasks. Such stability may reflect common biomechanical constraints of pinch production, shared neural drive to groups of muscles, or both. However, the observation of stable muscle synergies alone cannot distinguish among these possibilities, because similar muscle-level patterns may arise from different MU-level organizations.

In contrast to the relative stability observed at the muscle level, MU synergy similarity varied substantially across valid trials pairs. Some trial pairs showed highly stable MU synergies together with highly similar muscle synergies, indicating that similar muscle-level patterns can sometimes be supported by stable MU-level organizations. However, other trial pairs showed low MU synergy similarity despite high muscle synergy similarity. These cases suggest that the nervous system may achieve similar aggregate muscle activation patterns through different recruitment weights of the MUs. Although the tracked MUs may be a subset of the active shared MUs, high proportion of unstable MU-synergy similarity suggests different recruitment weights are not likely an artifact due to the synergy extraction and MU decomposition algorithms. Different coordination patterns involving the same MUs may be employed by the central nervous system depending on the task context. This phenomenon aligns well with simulation results where different MU partition synergies can aggregate to the same muscle synergies (Fig. 2). One alternative explanation of such flexible recruitment of MUs is that the recruitment order changes in a task-dependent manner (Najja J. Marshall et al. 2022). Size principle (Conwit et al. 1999) may contribute to the MU synergy multiplicity but not fundamentally falsify many-to-one mapping between MU synergy and muscle synergy. Physiological size-ordered pairing between recruitment thresholds and MUAP amplitudes slightly enhanced macroscopic synergy recoverability compared with random pairing (Supplementary Fig. S1), likely because assigning larger MUAPs to higher-threshold MUs prevents whole-muscle EMG from saturating prematurely as low-threshold MUs reach their firing-rate ceiling.

The relationship between MU synergy similarity and muscle synergy similarity was not uniform. When all pairs were pooled, MU synergy similarity was not significantly correlated with muscle synergy similarity. After restricting the analysis to MU-muscle synergy pairs with spatial and temporal correspondence, stable MU synergies were associated with higher muscle synergy similarity in only 3 of 5 analyzable subjects. This suggests that the same MU synergies may contribute to the expression of the same or different muscle synergies, depending on the subject and task context.

These findings have methodological implications for muscle synergy analysis. Muscle synergies remain useful for summarizing low-dimensional structure in multi-muscle EMG, but the present results caution against interpreting similarity of muscle synergy vectors as direct evidence for identical neural implementations. Because muscle-level synergies are extracted after substantial physiological and mathematical aggregation, they may obscure heterogeneity at the MU level. Multi-scale analysis combining muscle-level EMG, MU decomposition, and task-level behavior may therefore provide a more complete picture of motor coordination (Dernoncourt et al. 2025; Capsi-Morales et al. 2025). Current results also provide a novel perspective of interpreting muscle synergies that muscle synergies may be a by-product of MU synergies. Previous studies criticize muscle synergies may reflect biomechanical constraints but not true neural modules (Kutch and Valero-Cuevas 2012; Tresch and Jarc 2009). Other authors suggest that muscle synergies should be updated to MU synergies when investigating motor coordination (Hug et al. 2023; Levine et al. 2023; Hug et al. 2022). However, even if synergy is purely implemented at the MU level, muscle-level synergies may be still meaningful since they reflect the coarse-grained projections of underlying MU partition synergies (Fig. 3). There may be multiple levels of hierarchical synergistic control in the motor system.

Overall, these findings suggest a many-to-one mapping between MU synergies and muscle synergies. We propose a hierarchical synergistic control model to explain context-dependent recruitment of MU synergies. Stable MU synergies may reflect common input to a subset of MUs, whereas unstable MU synergies may reflect task-dependent recruitment or selective modulation. As shown in Figure 7, we here introduce a new synergy multiplicity concept that describes such phenomenon. Synergy multiplicity or degeneracy means the motor system itself serves as an underdetermined linear system that has many solutions to a given output requirement. The multiplicity/degeneracy phenomenon is broadly observed in many biological systems. For instance, Schulz et al. reported that variable ion-channel parameters could exactly produce the same output (Schulz et al. 2006). Similar network activities may originate from disparate circuit parameters (Marder and Goaillard 2006; Prinz et al. 2004). Such redundancy of solutions is helpful to maintain system stability and homeostasis. The dissociation between MU-level organization and muscle-level synergy similarity can be interpreted as an example of biological degeneracy, in which different lower-level structures can support similar functional outputs (Edelman and Gally 2001).

**Figure 7.**
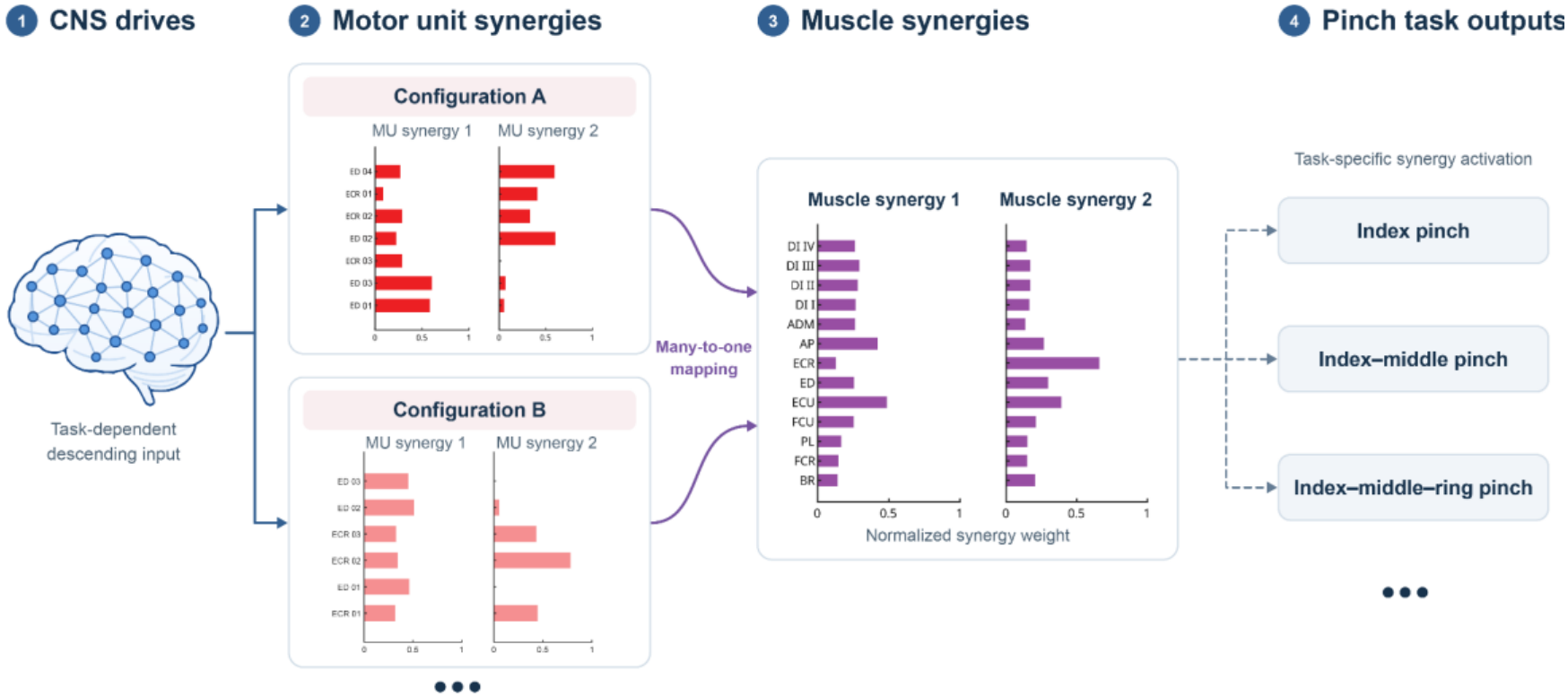
Conceptual model of the relationship between muscle synergies and motor unit synergies. The many-to-one mapping between motor unit synergies and muscle synergies inherently allows the central nervous system to flexibly select different motor unit synergies under different task demands.

A major limitation of this study is that downstream MU-level synergy analysis was restricted to five subjects with sufficient valid MU tracking across trials. Therefore, conclusions about MU synergy stability should be interpreted as applicable to the analyzable subset rather than the entire cohort. Also, the number of MUs decomposed is limited. With further advancement of recording techniques and decomposition algorithms, future studies could perform more comprehensive analysis with potentially more powerful results.

## Supplementary

**Figure S1.**
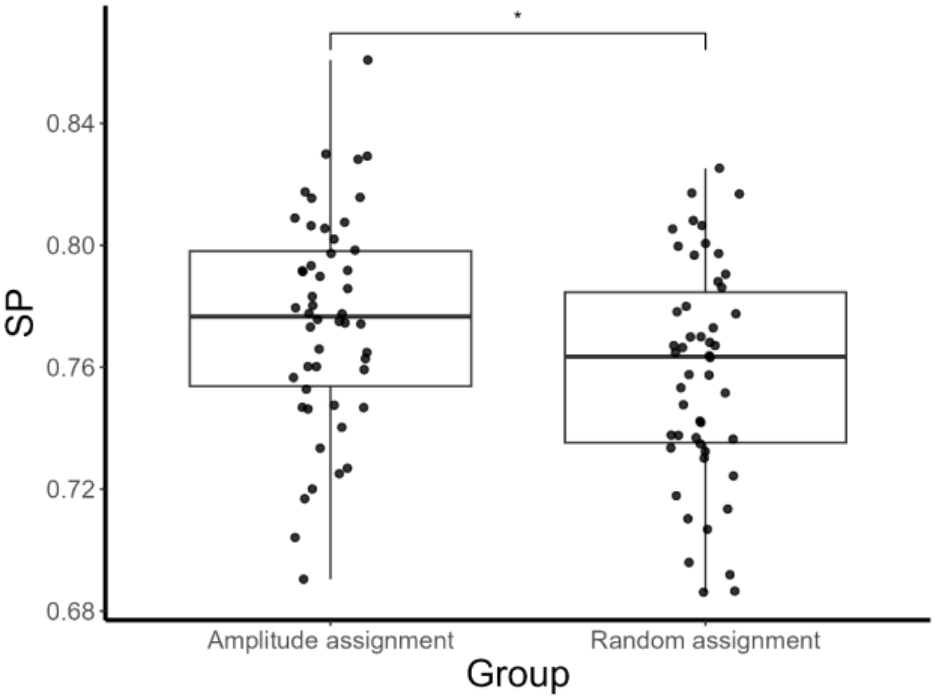
Recoverability of Muscle Synergy Is Significantly Higher Under the MUAP Amplitude-Assignment Condition Than Under the Random-Assignment Condition To assess which factors influence the recoverability of muscle synergies in the simulation experiments, we varied MUAP amplitude assignment based on MU recruitment threshold. When MUAPs were assigned to MUs according to their recruitment thresholds (**amplitude-assignment group**), recoverability—evaluated as the scalar product between the ground-truth and extracted muscle synergies from simulated EMG—was significantly higher than in the random-assignment group (**N = 50**; amplitude-assignment group: **0.78 ± 0.04**; random-assignment group: **0.76 ± 0.04**; **t(97.9) = 2.403, p = 0.018**).

## Notes

### Competing Interest Statement

The authors have declared no competing interest.

### Funding

- National Science Foundation of China-HK Research Grants Council Joint Research Schema
- Hong Kong Research Grants Council, Strategic Topics Grant: STG1/M-401/24-N
- Innovation and Technology Commission, Innovation & Technology Fund Guangdong-Hong Kong Technology Cooperation Funding Schema: GHP/166/23SZ
- Shenzhen Science and Technology Program: SGDX20240115105901002

## References

Ajiboye, A. B., and R. F. Weir. 2009. “Muscle Synergies as a Predictive Framework for the EMG Patterns of New Hand Postures.” Journal of Neural Engineering 6 (3): 036004. 10.1088/1741-2560/6/3/036004.

Avella, A. d’, A. Portone, L. Fernandez, and F. Lacquaniti. 2006. “Control of Fast-Reaching Movements by Muscle Synergy Combinations.” Journal of Neuroscience 26 (30): 7791–810. 10.1523/JNEUROSCI.0830-06.2006.

Avella, Andrea d’, Philippe Saltiel, and Emilio Bizzi. 2003. “Combinations of Muscle Synergies in the Construction of a Natural Motor Behavior.” Nature Neuroscience 6 (3): 300–308. 10.1038/nn1010.

Avrillon, Simon, François Hug, Stuart N. Baker, Ciara Gibbs, and Dario Farina. 2024. “Tutorial on MUedit: An Open-Source Software for Identifying and Analysing the Discharge Timing of Motor Units from Electromyographic Signals.” Journal of Electromyography and Kinesiology 77 (August): 102886. 10.1016/j.jelekin.2024.102886.

Barroso, Filipe O., Diego Torricelli, Juan C. Moreno, et al. 2014. “Shared Muscle Synergies in Human Walking and Cycling.” Journal of Neurophysiology 112 (8): 1984–98. 10.1152/jn.00220.2014.

Berger, Denise J., Marcella Masciullo, Marco Molinari, Francesco Lacquaniti, and Andrea d’Avella. 2020. “Does the Cerebellum Shape the Spatiotemporal Organization of Muscle Patterns? Insights from Subjects with Cerebellar Ataxias.” Journal of Neurophysiology 123 (5): 1691–710. 10.1152/jn.00657.2018.

Bizzi, E., V. C. K. Cheung, A. d’Avella, P. Saltiel, and M. Tresch. 2008. “Combining Modules for Movement.” Brain Research Reviews 57 (1): 1. 10.1016/j.brainresrev.2007.08.004.

Bizzi, E, F. Mussa-Ivaldi, and S. Giszter. 1991. “Computations Underlying the Execution of Movement: A Biological Perspective.” Science 253 (5017): 287–91. 10.1126/science.1857964.

Bizzi, Emilio, Simon F. Giszter, Eric Loeb, Fernando A. Mussa-Ivaldi, and Philippe Saltiel. 1995. “Modular Organization of Motor Behavior in the Frog’s Spinal Cord.” Trends in Neurosciences 18 (10): 442–46. 10.1016/0166-2236(95)94494-P.

Capsi-Morales, Patricia, Deren Y. Barsakcioglu, Manuel G. Catalano, Giorgio Grioli, Antonio Bicchi, and Dario Farina. 2025. “Merging Motoneuron and Postural Synergies in Prosthetic Hand Design for Natural Bionic Interfacing.” Science Robotics 10 (98): eado9509. 10.1126/scirobotics.ado9509.

Cheung, Vincent C. K., Lamberto Piron, Michela Agostini, Stefano Silvoni, Andrea Turolla, and Emilio Bizzi. 2009. “Stability of Muscle Synergies for Voluntary Actions after Cortical Stroke in Humans.” Proceedings of the National Academy of Sciences of the United States of America 106 (46): 46. 10.1073/pnas.0910114106.

Cheung, Vincent C. K., and Kazuhiko Seki. 2021. “Approaches to Revealing the Neural Basis of Muscle Synergies: A Review and a Critique.” Journal of Neurophysiology 125 (5): 1580–97. 10.1152/jn.00625.2019.

Chvatal, Stacie A., and Lena H. Ting. 2013. “Common Muscle Synergies for Balance and Walking.” Frontiers in Computational Neuroscience 7. 10.3389/fncom.2013.00048.

Conwit, R. A., D. Stashuk, B. Tracy, M. McHugh, W. F. Brown, and E. J. Metter. 1999. “The Relationship of Motor Unit Size, Firing Rate and Force.” Clinical Neurophysiology 110 (7): 1270–75. 10.1016/S1388-2457(99)00054-1.

Dai, Chenyun, and Xiaogang Hu. 2019. “Independent Component Analysis Based Algorithms for High-Density Electromyogram Decomposition: Experimental Evaluation of Upper Extremity Muscles.” Computers in Biology and Medicine 108 (May): 42–48. 10.1016/j.compbiomed.2019.03.009.

De Luca, C. J. 1985. “Control Properties of Motor Units.” Journal of Experimental Biology 115 (1): 125–36. 10.1242/jeb.115.1.125.

Del Vecchio, A., A. Holobar, D. Falla, F. Felici, R. M. Enoka, and D. Farina. 2020. “Tutorial: Analysis of Motor Unit Discharge Characteristics from High-Density Surface EMG Signals.” Journal of Electromyography and Kinesiology 53 (August): 102426. 10.1016/j.jelekin.2020.102426.

Del Vecchio, Alessandro, Carina Marconi Germer, Thomas M. Kinfe, et al. 2023. “The Forces Generated by Agonist Muscles during Isometric Contractions Arise from Motor Unit Synergies.” The Journal of Neuroscience 43 (16): 2860–73. 10.1523/JNEUROSCI.1265-22.2023.

Del Vecchio, Alessandro, Francesco Negro, Francesco Felici, and Dario Farina. 2017. “Associations between Motor Unit Action Potential Parameters and Surface EMG Features.” Journal of Applied Physiology 123 (4): 835–43. 10.1152/japplphysiol.00482.2017.

Del Vecchio, Alessandro, Francesco Negro, Ales Holobar, et al. 2019. “You Are as Fast as Your Motor Neurons: Speed of Recruitment and Maximal Discharge of Motor Neurons Determine the Maximal Rate of Force Development in Humans.” The Journal of Physiology 597 (9): 2445–56. 10.1113/JP277396.

Dernoncourt, François, Simon Avrillon, Tijn Logtens, Thomas Cattagni, Dario Farina, and François Hug. 2025. “Flexible Control of Motor Units: Is the Multidimensionality of Motor Unit Manifolds a Sufficient Condition?” *The Journal of Physiology*, February 18, JP287857. 10.1113/JP287857.

Desrochers, Etienne, Jonathan Harnie, Adam Doelman, Marie-France Hurteau, and Alain Frigon. 2019. “Spinal Control of Muscle Synergies for Adult Mammalian Locomotion.” The Journal of Physiology 597 (1): 1. 10.1113/JP277018.

Ebied, Ahmed, Eli Kinney-Lang, Loukianos Spyrou, and Javier Escudero. 2018. “Evaluation of Matrix Factorisation Approaches for Muscle Synergy Extraction.” Medical Engineering & Physics 57 (July): 51–60. 10.1016/j.medengphy.2018.04.003.

Edelman, Gerald M., and Joseph A. Gally. 2001. “Degeneracy and Complexity in Biological Systems.” Proceedings of the National Academy of Sciences 98 (24): 13763–68. 10.1073/pnas.231499798.

Farina, Dario, and Francesco Negro. 2015. “Common Synaptic Input to Motor Neurons, Motor Unit Synchronization, and Force Control.” Exercise and Sport Sciences Reviews 43 (1): 23–33. 10.1249/JES.0000000000000032.

Fuglevand, A. J., D. A. Winter, and A. E. Patla. 1993. “Models of Recruitment and Rate Coding Organization in Motor-Unit Pools.” Journal of Neurophysiology 70 (6): 2470–88. 10.1152/jn.1993.70.6.2470.

Funato, Tetsuro, Noriaki Hattori, Arito Yozu, et al. 2022. “Muscle Synergy Analysis Yields an Efficient and Physiologically Relevant Method of Assessing Stroke.” Brain Communications 4 (4): fcac200. 10.1093/braincomms/fcac200.

Hoyer, Patrik O. 2004. “Non-Negative Matrix Factorization with Sparseness Constraints.” Journal of Machine Learning Research 5 (December): 1457–69.

Hug, François, Simon Avrillon, Jaime Ibáñez, and Dario Farina. 2023. “Common Synaptic Input, Synergies and Size Principle: Control of Spinal Motor Neurons for Movement Generation.” The Journal of Physiology 601 (1): 11–20. 10.1113/JP283698.

Hug, François, Simon Avrillon, Aurélie Sarcher, Alessandro Del Vecchio, and Dario Farina. 2022. “Correlation Networks of Spinal Motor Neurons That Innervate Lower Limb Muscles during a Multi-joint Isometric Task.” *The Journal of Physiology*, July 13, JP283040. 10.1113/JP283040.

Ivanenko, Y. P., R. E. Poppele, and F. Lacquaniti. 2004. “Five Basic Muscle Activation Patterns Account for Muscle Activity during Human Locomotion.” J Physiol, 16.

Jarrassé, Nathanaël, Adriano Ribeiro, Anis Sahbani, Wael Bachta, and Agnes Roby-Brami. 2014. “Analysis of Hand Synergies in Healthy Subjects during Bimanual Manipulation of Various Objects.” Journal of NeuroEngineering and Rehabilitation 11 (1): 113. 10.1186/1743-0003-11-113.

Jiang, Xinyu, Xiangyu Liu, Jiahao Fan, et al. 2021. “Open Access Dataset, Toolbox and Benchmark Processing Results of High-Density Surface Electromyogram Recordings.” IEEE Transactions on Neural Systems and Rehabilitation Engineering 29: 1035–46. 10.1109/TNSRE.2021.3082551.

Kutch, Jason J., and Francisco J. Valero-Cuevas. 2012. “Challenges and New Approaches to Proving the Existence of Muscle Synergies of Neural Origin.” PLoS Computational Biology 8 (5): e1002434. 10.1371/journal.pcbi.1002434.

Latash, Mark L. 2018. “Muscle Coactivation: Definitions, Mechanisms, and Functions.” Journal of Neurophysiology 120 (1): 1. 10.1152/jn.00084.2018.

Latash, Mark L., John P. Scholz, and Gregor Schöner. 2007. “Toward a New Theory of Motor Synergies.” Motor Control 11 (3): 276–308. 10.1123/mcj.11.3.276.

Lecce, Edoardo, Alessandra Conti, Stefano Nuccio, Francesco Felici, and Ilenia Bazzucchi. 2024. “Characterising Sex-related Differences in Lower- and Higher- threshold Motor Unit Behaviour through High-density Surface Electromyography.” Experimental Physiology 109 (8): 1317–29. 10.1113/EP091823.

Lee, Daniel D., and H. Sebastian Seung. 1999. “Learning the Parts of Objects by Non-Negative Matrix Factorization.” Nature 401 (6755): 6755.

Lee, Daniel D., and H. Sebastian Seung. 2001. “Algorithms for Non-Negative Matrix Factorization.” In Advances in Neural Information Processing Systems 13, edited by T. K. Leen, T. G. Dietterich, and V. Tresp. MIT Press. http://papers.nips.cc/paper/1861-algorithms-for-non-negative-matrix-factorization.pdf.

Levine, Jackson, Simon Avrillon, Dario Farina, François Hug, and José L. Pons. 2023. “Two Motor Neuron Synergies, Invariant across Ankle Joint Angles, Activate the Triceps Surae during Plantarflexion.” The Journal of Physiology 601 (19): 4337–54. 10.1113/JP284503.

Marder, Eve, and Jean-Marc Goaillard. 2006. “Variability, Compensation and Homeostasis in Neuron and Network Function.” Nature Reviews Neuroscience 7 (7): 563–74. 10.1038/nrn1949.

Milner-Brown, H. S., and R. B. Stein. 1975. “The Relation between the Surface Electromyogram and Muscular Force.” The Journal of Physiology 246 (3): 549–69. 10.1113/jphysiol.1975.sp010904.

Najja J. Marshall, Joshua I. Glaser, Eric M. Trautmann, et al. 2022. “Flexible Neural Control of Motor Units.” Nature Neuroscience 25 (11): 1492–504. 10.1038/s41593-022-01165-8.

Negro, Francesco, Silvia Muceli, Anna Margherita Castronovo, Ales Holobar, and Dario Farina. 2016. “Multi-Channel Intramuscular and Surface EMG Decomposition by Convolutive Blind Source Separation.” Journal of Neural Engineering 13 (2): 026027. 10.1088/1741-2560/13/2/026027.

Prinz, Astrid A., Dirk Bucher, and Eve Marder. 2004. “Similar Network Activity from Disparate Circuit Parameters.” Nature Neuroscience 7 (12): 1345–52. 10.1038/nn1352.

Sahinis, Chrysostomos, Ioannis G. Amiridis, Theodoros M. Kannas, Dario Farina, Roger M. Enoka, and Eleftherios Kellis. 2024. “Distinct Neural Drives along the Semitendinosus Muscle.” Medicine & Science in Sports & Exercise 56 (12): 2338–48. 10.1249/MSS.0000000000003530.

Schulz, David J., Jean-Marc Goaillard, and Eve Marder. 2006. “Variable Channel Expression in Identified Single and Electrically Coupled Neurons in Different Animals.” Nature Neuroscience 9 (3): 356–62. 10.1038/nn1639.

Tanzarella, Simone, Silvia Muceli, Marco Santello, and Dario Farina. 2021. “Synergistic Organization of Neural Inputs from Spinal Motor Neurons to Extrinsic and Intrinsic Hand Muscles.” The Journal of Neuroscience 41 (32): 6878–91. 10.1523/JNEUROSCI.0419-21.2021.

Tanzarella, Simone, Silvia Muceli, Alessandro Del Vecchio, Andrea Casolo, and Dario Farina. 2020. “Non-Invasive Analysis of Motor Neurons Controlling the Intrinsic and Extrinsic Muscles of the Hand.” Journal of Neural Engineering, ahead of print. 10.1088/1741-2552/aba6db.

Taylor, Christopher A., Brian H. Kopicko, Francesco Negro, and Christopher K. Thompson. 2022. “Sex Differences in the Detection of Motor Unit Action Potentials Identified Using High-Density Surface Electromyography.” Journal of Electromyography and Kinesiology 65 (August): 102675. 10.1016/j.jelekin.2022.102675.

Tresch, Matthew C., and Anthony Jarc. 2009. “The Case for and against Muscle Synergies.” Current Opinion in Neurobiology 19 (6): 601–7. 10.1016/j.conb.2009.09.002.

Turvey, M. T. 2007. “Action and Perception at the Level of Synergies.” Human Movement Science 26 (4): 657–97. 10.1016/j.humov.2007.04.002.

Yao, Wanxiang, Rew J. Fuglevand, and Roger M. Enoka. 2000. “Motor-Unit Synchronization Increases EMG Amplitude and Decreases Force Steadiness of Simulated Contractions.” Journal of Neurophysiology 83 (1): 441–52. 10.1152/jn.2000.83.1.441.

Yarossi, Mathew, Dana H. Brooks, Deniz Erdoğmuş, and Eugene Tunik. 2022. “Similarity of Hand Muscle Synergies Elicited by Transcranial Magnetic Stimulation and Those Found during Voluntary Movement.” Journal of Neurophysiology 128 (4): 994–1010. 10.1152/jn.00537.2020.

